# Genome-wide transposon mutagenesis identifies *Mycobacterium abscessus* genes required for persistent infection of immunocompetent zebrafish

**DOI:** 10.64898/2026.12.22.775969

**Authors:** Manitosh Pandey, Denise Wee, David M Costa, Quang-Dinh Tran, Mark Foreman, Daniel Barkan, Stefan H Oehlers

## Abstract

*Mycobacterium abscessus* is the cause of important chronic nontuberculous mycobacterial infections however little is known about the molecular effectors utilised by this bacterium to survive in the host during persistent infection. Here we use transposon mutagenesis to identify *M. abscessus* genes necessary for 4 weeks of persistence in the immunocompetent adult zebrafish model. We identified 43 *in vivo* essential genes including two genes in the ESX-3 secretion system. We validate the functions of two independent bacterial resilience pathways in surviving the transition to host colonisation. We find *MAB_2172*, the ortholog of the *Mycobacterium tuberculosis* 20S proteasome component *prcB*, is required for degradation of pup-tagged substrates, and *MAB_3060*, the ortholog of the *M. tuberculosis recA* DNA repair gene, by are required for adaptation to long term colonisation of the host. We confirm the conserved function of these two genes in *M. abscessus* through *in vitro* functional assays and panels of stressors. Additionally, we find loss of *MAB_3060c* sensitises *M. abscessus* to the DNA-targeting fluoroquinolone antibiotics ciprofloxacin and moxifloxacin. In this work we identify factors necessary for the success of the opportunistic pathogen *M. abscessus* that are conserved with and potentially unique from *Mycobacterium tuberculosis* pathogenesis.

## Introduction

*Mycobacterium abscessus* is an increasingly prevalent and difficult to treat member of the non-tuberculous mycobacteria (NTM) family associated primarily with pulmonary infections in patients with underlying structural lung disease. The global diversity of *M. abscessus* strains has been highlighted by genomic analyses suggesting an important role for *M. abscessus* virulence genes in successful infection (1–5).

The most well recognised *M. abscessus* virulence determinant is rough colony morphology caused by loss of glycopeptidolipids on the cell surface. This unmasking of the *M. abscessus* cell surface to the immune system drives immunopathology in a range of animal models and is associated with rapid lung function decline in pulmonary *M. abscessus* patients (6–10). The type VII secretion systems ESX3 and ESX4 are the best studied *M. abscessus* virulence factors, and are required for bacterial survival inside host macrophages (11–15). Identification of *M. abscessus* virulence factors has been achieved by candidate gene reverse genetics approaches with candidate genes chosen for targeting based on homology to previously characterised *Mycobacterium tuberculosis* virulence factors or forward genetic approaches using strain variation (1), transcriptional induction (16), or random mutagenesis (13, 14).

Transposon insertion sequencing (Tn-seq) is a powerful forward genetics tool to identify bacterial virulence factors. Initial applications to *M. abscessus* were pivotal in the identification of colony morphology and virulence determinants through *in vitro* phenotypic selection screens (13, 14, 17, 18). The last 5 years has seen an explosion in *M. abscessus* Tn-seq reports expanding with saturated mutagenesis tools allowing definition of gene essentiality across the ATCC 19977 genome and the pangenome (19–22), antibiotic and phage resistance (23–28), and *in vitro* models of pulmonary infection (29–31). The first *in vivo M. abscessus* Tn-seq screen, in a mouse model of acute extrapulmonary infection, was also notable for exploring the morphotype-specific essentiality of *M. abscessus* genes (32).

Most diagnosed *M. abscessus* infections occur as chronic pulmonary infections in patients with underlying respiratory diseases such as Cystic fibrosis, post-tuberculosis lung disease, chronic obstructive pulmonary disease, and bronchiectasis but otherwise intact immune systems. Mouse *M. abscessus* pulmonary infection models have struggled reproduce this susceptibility to chronic infection as the intact mouse immune system is able to clear pulmonary infection within weeks precluding the use of mice as a host for forward genetic analysis of *M. abscessus* virulence determinants (33–35). Zebrafish are natural hosts for mycobacteria including *Mycobacterium chelonae*, the closest genetic relative to *M. abscessus*, which causes chronic granulomatous infection in immunocompetent zebrafish (36). Pertinent to the implementation of Tn-seq screening, the adult zebrafish-*M. marinum* infection model sustains high *M. abscessus* burden for at least weeks-months and is responsive to immunomodulation demonstrating the intact immune system exerts selective pressure (6, 37, 38). Here we applied Himar-1 transposon-mediated mutagenesis to identify *M. abscessus* genes essential for persistent *in vivo* infection of adult zebrafish.

## Results

### *In vitro* characterisation of Himar-1 transposon library

We utilised the Himar-1 transposon system to generate a transposon insertion library in the *M. abscessus* ATCC 19977 smooth colony strain (Figure 1A). Our library (N1) contained 29,359 of 91,240 TA insertions achieving 32.2% coverage when recovered onto 7H10 agar supplemented with OADC and zeocin (Figure 1B, Supplementary File 1). TRANSIT-HMM classified 194 genes as essential (ES), 399 as growth defect (GD), 4,320 as non-essential (NE), and 1 as growth advantage (GA); 6 genes were unclassified because they lacked sufficient TA sites. We verified the functional coverage of our library by comparison to the *in vitro* essential genes identified from three previous studies of the ATCC 19977 strain (20, 22, 32), our library had a 86 out of 326 overlap with Rifat *et al.*, a 5 out of 20 (study states 362 essential genes but data only provides 20 named genes) overlap with Akusobi *et al.,* and a 79 out of 304 overlap with Ross *et al.* (Figure 1C, Supplementary File 1). We detected 95 *in vitro* essential genes unique to our growth conditions.

**Figure 1:**
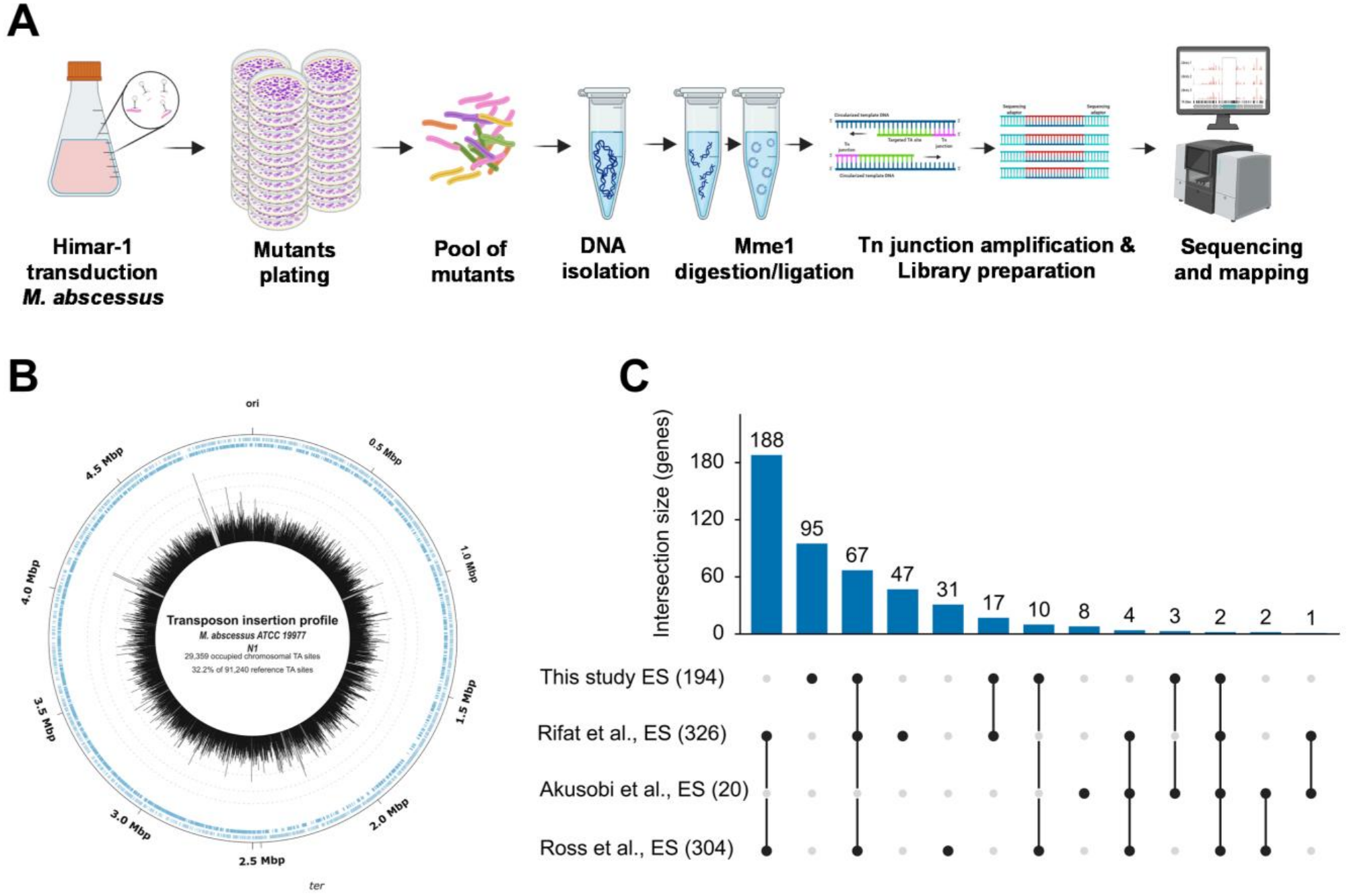
Himar-1 transposon mutagenesis of *M. abscessus* A. Schematic representation of the *M. abscessus in vitro* transposon (Tn) sequencing workflow used to generate the N1 library used in this study. B. Distribution of N1 library Tn insertion sites mapped across the *M. abscessus* ATCC 19977 genome NC_010397.1 (5,067,172 bp). Light and dark blue outer rim mark the location of coding genes on the forward and reverse strands around the chromosome respectively. Black radial marks indicate Tn insertion sites and height indicates the number of distinct N1 insertion sites assigned to each insertion site. C. UpSet plot comparison of the *in vitro* essential gene list between our N1 library and published studies (Rifat et al. 2021, Akusobi et al. 2022, Ross et al 2025). Each UpSet column represents an exact set intersection; the connected dots below it indicate which lists are included, and the bar height gives the number of genes in that intersection.

### Infection of adult zebrafish identifies *in vivo* essential *M. abscessus* genes

We infected 10 adult zebrafish with aliquots containing 2×10^6^ CFU of the *M. abscessus* transposon insertion library and recovered surviving bacteria at 4 weeks post infection onto 7H10 agar prior to genomic DNA extraction and sequencing (Figure 2A). We calculated that this input provided ∼68 CFU/mutant coverage of the *M. abscessus* genome in the initial inoculum.

**Figure 2:**
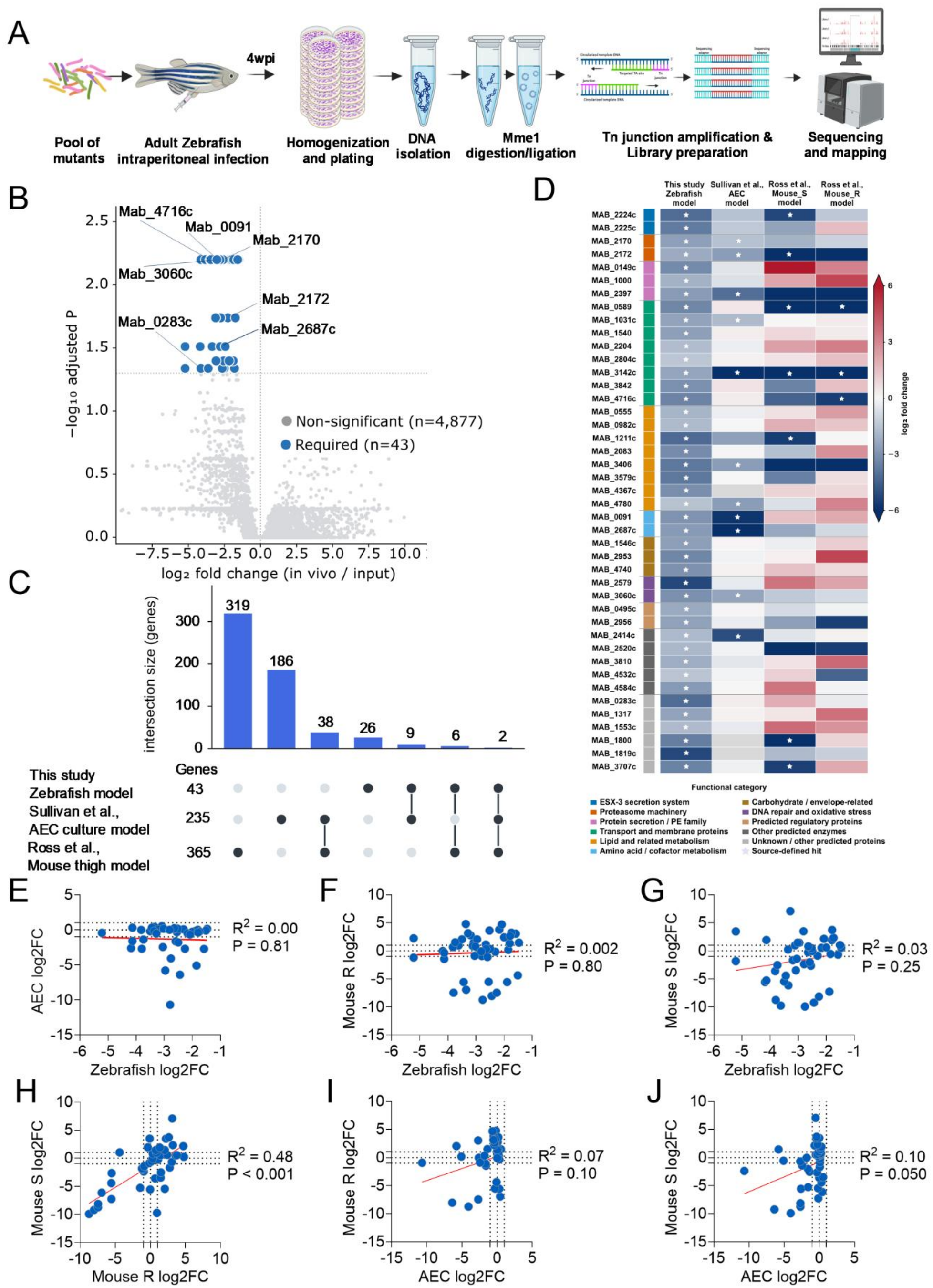
Identification of zebrafish-essential *M. abscessus* genes A. Schematic representation of *M. abscessus in vivo* transposon sequencing workflow to identify zebrafish-essential genes in the adult zebrafish infection model. B. Volcano plot representation of *in vivo M. abscessus* essential hits of genes with statistically significant reduction in reads following inoculation into adult zebrafish (adj. P < 0.05 and log2FC < −1.0; n = 43 indicated in blue). Full dataset is available in Supplementary File 2, Sheet 1. C. UpSet plot representation of *M. abscessus* essential gene concordance between this study and the Sullivan 2023 airway epithelial cell and Ross 2025 mouse thigh infection (smooth and rough *M. abscessus* pooled) model studies. Numbers indicate gene counts in each exclusive or shared zone. Full dataset is available in Supplementary File, Sheet 2. D. Heatmap visualisation comparing the essentiality of the 43 zebrafish-essential genes across the Sullivan 2023 airway epithelial cell and Ross 2025 mouse thigh infection model studies. Cell colour encodes the depletion or essentiality call for each gene study pair (blue is depleted, red is enriched). Stars indicate statistical significance. Full dataset is available in Supplementary File, Sheet 4. E. Correlation plot of the log2FC values of the 43 zebrafish-essential genes from our zebrafish study and the Sullivan 2023 airway epithelial cell study (AEC). Statistics are derived from a linear regression. F. Correlation plot of the log2FC values of the 43 zebrafish-essential genes from our zebrafish study and the Ross 2025 rough *M. abscessus* mouse thigh infection model (R). Statistics are derived from a linear regression. G. Correlation plot of the log2FC values of the 43 zebrafish-essential genes from our zebrafish study and the Ross 2025 smooth *M. abscessus* mouse thigh infection model (S). Statistics are derived from a linear regression. H. Correlation plot of the log2FC values of the 43 zebrafish-essential genes from the Ross 2025 rough (R) and smooth (S) *M. abscessus* mouse thigh infection models. Statistics are derived from a linear regression. I. Correlation plot of the log2FC values of the 43 zebrafish-essential genes from the Sullivan 2023 airway epithelial cell study (AEC) and the Ross 2025 rough *M. abscessus* mouse thigh infection model (R). Statistics are derived from a linear regression. J. Correlation plot of the log2FC values of the 43 zebrafish-essential genes from the Sullivan 2023 airway epithelial cell study (AEC) and the Ross 2025 smooth *M. abscessus* mouse thigh infection model (S). Statistics are derived from a linear regression.

Our analysis detected 43 *in vivo* essential genes and no genes passed the cutoffs to provide a growth advantage (Figure 2B, Supplementary File 2). Comparison to unsaturated screens carried out with selection in *in vitro* phagocyte infection models did not find any overlap with our 43 zebrafish-essential genes (13, 14) (Supplementary File 2). Further comparison to the saturated screen with selection in the airway epithelial cell infection model by Sullivan *et al.* found an overlap of 11 out of our 43 genes (31) (Figure 2C, Supplementary File 2). Comparison with the two saturated transposon screens performed in a mouse thigh acute abscess infection model performed by Ross *et al.* revealed an overlap of eight genes with the 43 genes identified in our screen (Figure 2C, Supplementary File 2). The relative overlaps were noticibly smaller between the zebrafish and either of the other studies compared to the overlap between the airway epithelial cell and mouse thigh models indicating the potential for more or stronger unique selection pressures in the zebrafish model. Across the Sullivan *et* al (smooth *M.* abscessus clinical strain), Ross et al. (smooth ATCC *M. abscessus* and rough ATCC *M. abscessus*), and our study (smooth ATCC M. abscessus), only *Mab_2172* and *Mab_3142c* were identified as essential across all four systems (31, 32).

Two *in vivo* essential genes were identified within the known virulence factor ESX-3, *Mab_2224c (eccE3)* and *Mab_2225c (mycP3)*. Ross et al also identified *Mab_2224c (eccE3)* as essential in the smooth but not the rough colony morphotype reinforcing the importance of ESX-3 as the major node of interaction between *M. abscessus* and the host immune system (32).

Of our 43 genes, we identified one case where the gene of interest had been previously studied. The dehydratase *Mab_4780* (*hadB*) is necessary for the virulence of rough *M. abscessus* in zebrafish embryo infection models correlated to cord formation (39). Our identification of *Mab_4780 (hadB)* in a smooth *M. abscessus* background, with relatively little extracellular cording growth (6), suggests the role of mycolic acid synthesis is important for adaptation to survival in the host across *M. abscessus* colony morphotype.

The 43 genes included 11 genes without known function (Figure 2D). The largest share of genes were annotated into metabolic processes (15 of 25 genes with annotated functional category), across amino acid, carbohydrate, coenzyme, inorganic ion, and lipid categories. The second largest annotated group of genes were involved in membrane transport and efflux processes (7 of 25 genes with annotated functional category). As expected, the share of metabolic and translation annotated classifications demonstrated enrichment for genes involved in adapting to the host environment from *in vitro* culture conditions.

Correlation analyses of the gene insertion counts log2FC values of 43 zebrafish-essential genes from the Sullivan and Ross studies with our data failed to identify statistically meaningful correlation between the zebrafish and published datasets (Figure 2E-J, Supplementary File 2). For comparison, the 43 zebrafish-essential genes generated a clear correlation between the smooth and rough *M. abscessus* mouse thigh datasets and a borderline correlation between the airway epithelium and smooth *M. abscessus* mouse thigh datasets (Figure 2H and 2J).

Log2FC was compared across studies without considering statistical significance. Genes were classed as essential: Log2FC<-1, non-essential:-1<Log2FC<1, or fitness-limiting: Log2FC>1. Concordance was scored as the gene sitting in the same class across studies, ambiguous was scored if the gene was non-essential in only one study, and discordance was score if the gene was essential in one study and fitness-limiting in the other. Three genes from the 43 gene panel did not map to the airway epithelium dataset.

We compared the direcitonality of gene insertion count changes from the Sullivan and Ross studies with the 43 zebrafish-essential genes (Figure 2E-J, Table 1, Supplementary File 2). These comparisons provided more evidence of morphotype-specific gene essentiality in *M. abscessus*, first investigated by Ross *et al*. (32), with the zebrafish and airway epthelium gene sets having higher concordance with the smooth *M. abscessus* mouse thigh data (47% and 45%, respectively) than the rough *M. abscessus* mouse thigh data (28% and 30%, respectively). The discordance rates suggest the adult zebrafish model is less related to the airway epithelium and mouse thigh infection models (42% and 28% zebrafish to rough and smooth mouse thigh infection respectively) than the airway epithelium and mouse thigh infection models are to each other (8% and 3% airway epithelium to rough and smooth mouse thigh infection respectively).

**Table 1:** Comparison of the 43 zebrafish-essential gene set across published *M. abscessus* Tnseq infection studies.

| Comparison | Reference | Concordant gene number (% of total) | Ambiguous gene number (% of total) | Discordant gene number (% of total) |
|---|---|---|---|---|
| Zebrafish vs airway epithelium | (31) | 14 (35%) | 26 (65%) | 0 (0%) |
| Zebrafish vs rough strain mouse thigh | (32) | 12 (18%) | 13 (40%) | 18 (42%) |
| Zebrafish vs smooth strain mouse thigh | (32) | 20 (47%) | 12 (27%) | 11 (26%) |
| Rough strain mouse thigh vs smooth strain mouse thigh | (32) | 21 (49%) | 17 (39%) | 5 (12%) |
| Airway epithlium vs rough strain mouse thigh | (31, 32) | 12 (30%) | 25 (62%) | 3 (8%) |
| Airway epithlium vs smooth strain mouse thigh | (31, 32) | 18 (45%) | 21 (52%) | 1 (3%) |

To more precisely compare the correlation of only essential genes, we replotted only genes with a log2FC < −1.0 across both comparator groups (Supplementary Figure 1). This subgroup analysis again failed to find any meaningful correlation between the zebrafish essential genes with the airway epithelium or either of mouse thigh infection models (Supplementary Figure 1A-C). As a positive control since only concordant genes were included, this subgroup analysis increased the correlation between mouse-mouse groups (Supplementary Figure 1D). Interestingly, the removal of ambiguous and discordant genes increased the correlation between airway epithelium and rough *M. abscessus* mouse thigh infection to statistical significance (Supplementary Figure 1E), as well as strengthening the correlation between airway epithelium and smooth *M. abscessus* mouse thigh infection (Supplementary Figure 1F). Together these data suggest the selective pressures exerted by the chronic adult zebrafish infection model are distinct from the acute infection models.

### Adaptation of *M. abscessus* to zebrafish hosts is mediated by upregulation of ESX-3 secretion system and lipid metabolism genes

Transcriptomic and essentiality analyses of pathogen genomes during adaptation to infection settings aim to describe what could function and what is necessary to survive, respectively. We next compared our previously published RNAseq dataset (NCBI SRA Bioproject PRJNA1267787) of rough colony morphotype *M. abscessus* profiled in 7H9 broth culture and at 6 days post infection in zebrafish embryos to our Tnseq dataset of smooth colony morphotype *M. abscessus* profiled on 7H10 agar and at 4 weeks post infection in adult zebrafish (38).

Overall comparison of the two datasets did not reveal any global correlation between transcriptional adaptation to infection and gene essentiality (Supplementary Figure 2A). Restricting analysis to only the 1300 differentially expressed genes with matching Tnseq reads also did not reveal any correlation between gene transcription and essentiality (Supplementary Figure 2B). Furthermore, there was no meaningful correlation between the log2FC of Tn insertions and RNAseq reads across the 43 zebrafish-essential genes (Supplementary Figure 2C), nor were the correlative statistics improved by subset analysis of only the 10 differentially expressed genes among the 43 zebrafish-essential genes (Supplementary Figure 2D).

Of the 43 zebrafish-essential genes, 9 were upregulated and 1 was downregulated in the RNAseq dataset (21% up, 2% down). Compared to the genome-wide numbers of 547 upregulated and 768 downregulated across the RNAseq dataset (11% up, 15% down) this demonstrates Tnseq generates hits enriched for *M. abscessus* genes that are transcriptionally upregulated during adaptation to infection (Figure 3A).

**Figure 3:**
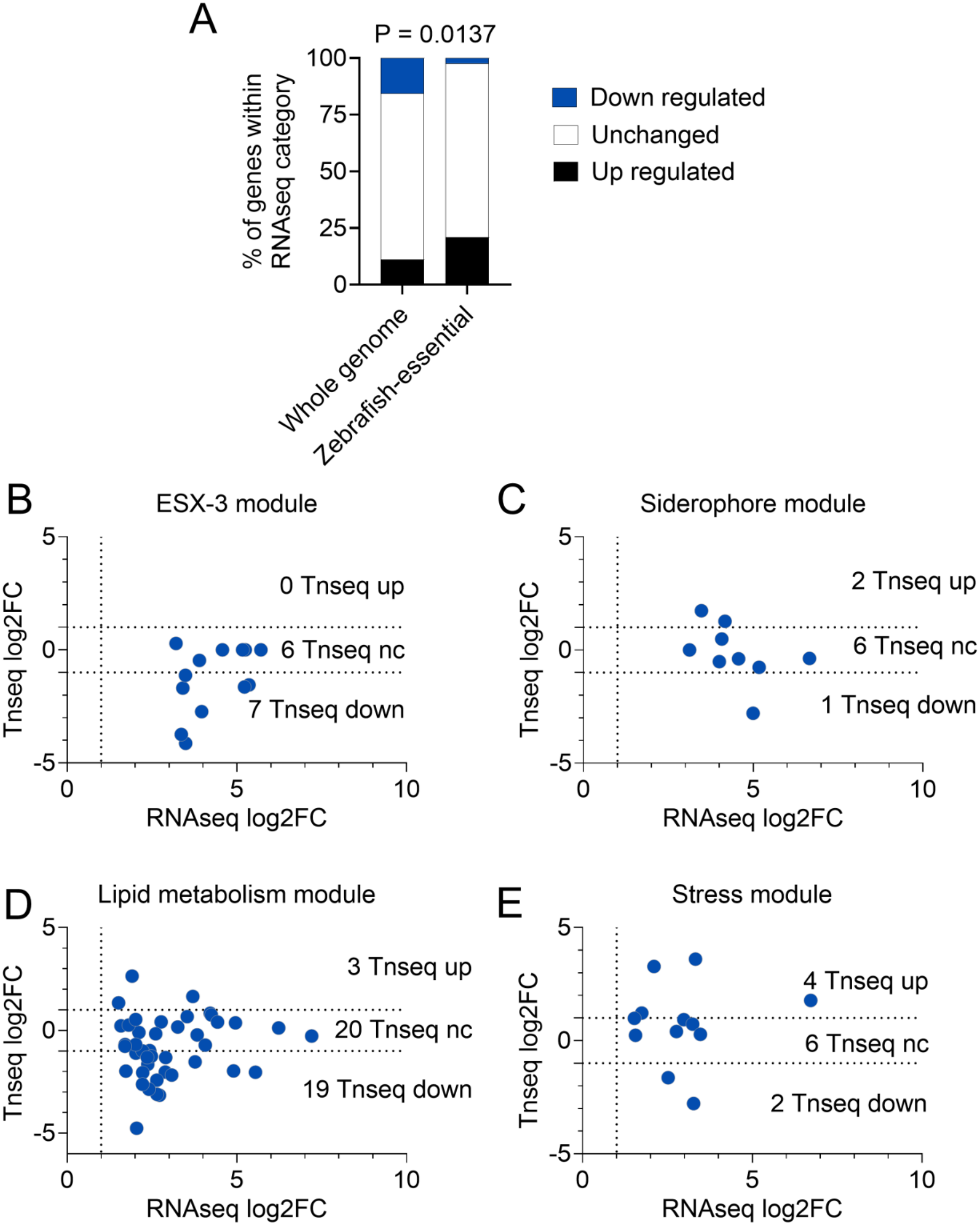
Reduced tolerance of infection-upregulated *M. abscessus* ESX-3 and lipid metabolism genes to Tnseq insertions during adult zebrafish infection A. Proportions of genes with log2FC>1 (up regulated), 1>log2FC>-1 (unchanged), and log2FC<-1 (down regulated) and padj values<0.045 from Wee 2025. Whole genome refers to 4920 genes with corresponding Tnseq data, zebrafish-essential refers to the 43 gene module described in Figure 2. Statistical testing by Chi squared test. B. Correlation plot of the log2FC values from axenic culture to zebrafish infection models of ESX-3 module gene transcriptional response from Wee 2025 and Tnseq insertions from this study. C. Correlation plot of the log2FC values from axenic culture to zebrafish infection models of siderophore module gene transcriptional response from Wee 2025 and Tnseq insertions from this study. D. Correlation plot of the log2FC values from axenic culture to zebrafish infection models of lipid metabolism module gene transcriptional response from Wee 2025 and Tnseq insertions from this study. E. Correlation plot of the log2FC values from axenic culture to zebrafish infection models of stress module gene transcriptional response from Wee 2025 and Tnseq insertions from this study. Genes included in each module are listed in Supplementary File 2, Sheet 7.

Our RNAseq analysis highlighted increased expression of ESX-3 secretion system, siderophore biosynthesis, lipid metabolism, and stress response genes in zebrafish embryos compared to 7H9 broth culture as a bacterial signature of adaptation to *in vivo* infection (38). Cross referencing these gene lists we identified *Mab_2224c (eccE3)* and *Mab_2225c (mycP3)* as components to the ESX-3 secretion system module, and *Mab_3810* from the lipid metabolism gene module from our 43 zebrafish-essential gene list. We further plotted the Tnseq log2FC of each gene module to determine if these gene modules contained fewer insertions after selection in adult zebrafish correlating gene expression with importance for survival *in vivo* (Figure 3B-E, Supplementary File 2). As predicted by containing statistically-significant *in vivo* essential genes, more of the Tnseq log2FC scores of genes in the ESX-3 (Figure 3B) and lipid metabolism (Figure 3D) gene modules were <-1 than>1, indicating underrepresentation of insertions in bacteria recovered from infection. No such signature was observed in the siderophore (Figure 3C) or stress response (Figure 3E) modules suggesting that while these functions are upregulated in the zebrafish embryo infection system, they are not critical for *M. abscessus* survival in adult zebrafish.

Together these data demonstrate examples of conserved infection biology between *M. abscessus* infection of adult zebrafish and zebrafish embryos. Primarily around ESX-3, the major *M. abscessus* virulence factor secretion system, and rewiring lipid metabolism during host colonisation.

### The *MAB_2172* locus encodes a proteosome component and is required for growth under immune pressure

Our *in vivo* Tnseq screen identified two hits within the same operon: *Mab_2170* and *Mab_2172* (Supplementary Figure 3A). Both genes were significantly depleted in the Sullivan *et al.* airway epithelial cell study and the Ross *et al.* mouse thigh infection smooth *M. abscessus* infection models (Figure 2D). The *Mab_2170-2173* operon is homologous to the *M. tuberculosis* 20S proteasome locus with *Mab_2170* corresponding to *dop*, a bidirectional depupylase and pup ligase, and *Mab_2172* corresponding to *prcB*, a structural component of the proteasome.

Consistent with our *in vitro* Tnseq data, targeted insertion mutation of *Mab_2170* or *MAB_2172* (Supplementary Figure 3B-E), did not affect the growth of *M. abscessus* in rich 7H9 media (Figure 4A). The Δ*Mab_2172* mutant strain was less fit relative to either the parental WT or the Δ*Mab_2170* strains in THP-1 infection assays (Figure 4B), and in zebrafish embryos (Figure 4C). Surprisingly, the Δ*Mab_2170* strain behaved equivalent to WT in the mono-infection assays suggesting dynamic depupylation is not as important as proteasome function during adaption to host immune pressure.

**Figure 4:**
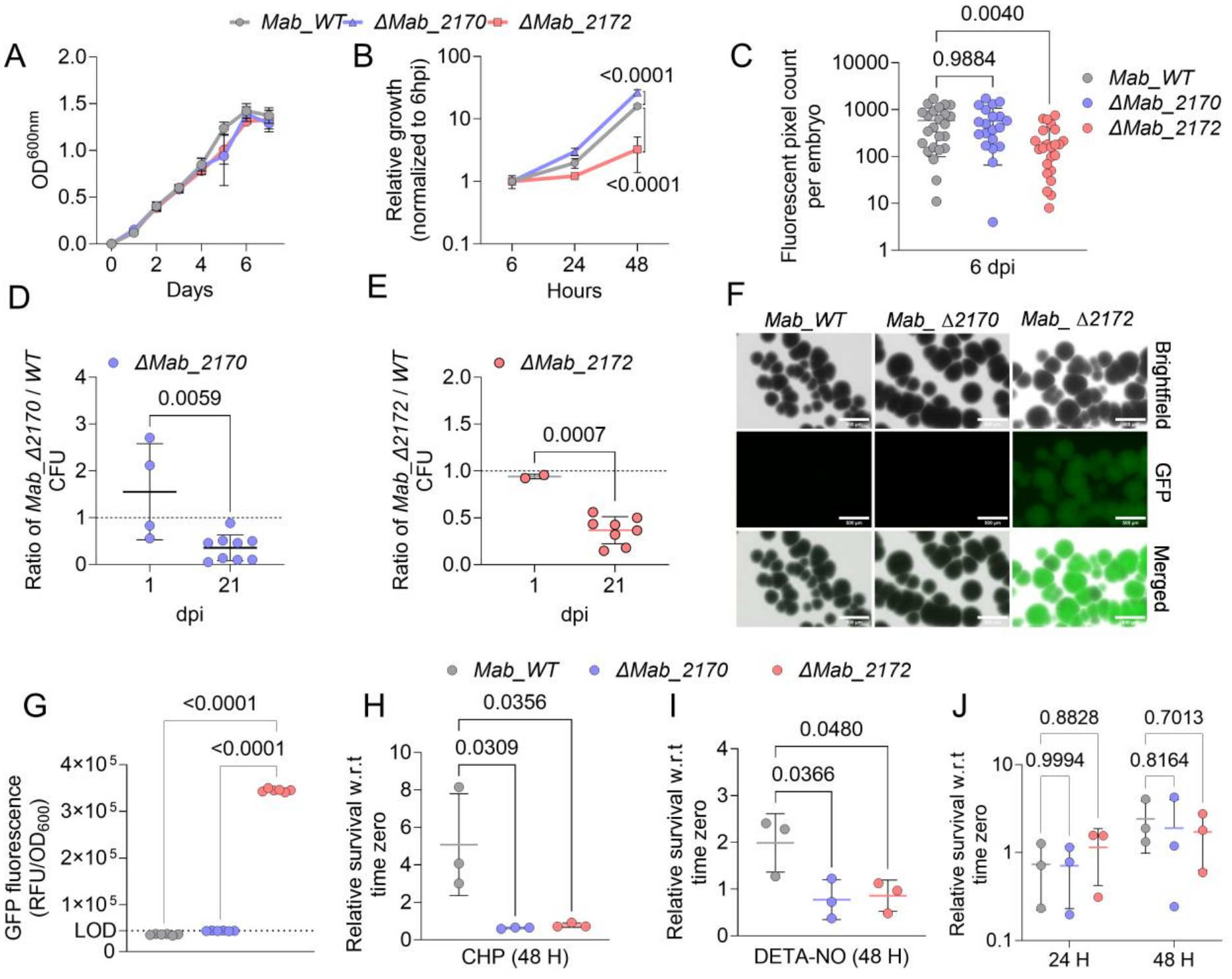
The proteasome component Mab_2172 is required for *M. abscessus* growth under immune pressure A. Growth of wild-type (WT), *ΔMab_2170*, and *ΔMab_2172* strains in 7H9 medium measured by optical density at 600 nm (OD₆₀₀). B. Relative intracellular growth of *M. abscessus* in THP-1 cells relative to the intracellular bacterial load at 6 hours post infection (hpi). Data points are averages of technical replicates of a representative experiment. C. Estimation of *M. abscessus* burden in zebrafish embryos by fluorescent pixel count at 6 days post infection (dpi). Each point represents one embryo, data is representative of three biological replicates. D. Schematic describing bacterial competition assay in adult zebrafish infection model. D. Relative proportions of WT and *ΔMab_2170 M. abscessus* in an adult zebrafish competition assay. Each point represents the relative ratio of bacterial colony forming units (CFU) recovered from a single animal at either 1 or 21 days post infection (dpi). E. Relative proportions of WT and *ΔMab_2172 M. abscessus* in an adult zebrafish competition assay. Each point represents the relative ratio of bacterial colony forming units (CFU) recovered from a single animal at either 1 or 21 days post infection (dpi). F. Representative bright-field, Pup-GFP GFP fluorescence, and merged images of *M. abscessus* colonies grown on 7H10 agar. Scale bar indicates m. G. Quantification of GFP fluorescence from liquid cultures of *M. abscessus*, expressed as relative fluorescence units (RFU) normalized to OD₆₀₀. The dashed line indicates the limit of detection. H. Relative survival of liquid *M. abscessus* cultures following 48 hours of *in vitro* oxidative stress with cumene hydroperoxide (CHP). I. Relative survival of liquid *M. abscessus* cultures following 48 hours of *in vitro* nitrosative stress with DETA-NONOate. J. Relative survival of liquid *M. abscessus* cultures following 24 and 48 hours of *in vitro* alkylating stress with MMS. WT, *ΔMab_2170*, and *ΔMab_2172* are data are colourised in gray, blue, and red, respectively. Error bars indicate standard deviation. Statistical comparisons were performed using two-way ANOVA (B), one-way ANOVA (C, G–J), and unpaired *t*-tests (D-E). P values are shown above the corresponding comparisons.

To investigate the role of these genes in *M. abscessus* proteasome function we first introduced the pMN402-pupGFP plasmid encoding a pupylated GFP to act as a readout of pup-mediated proteosome function (40). We observed increased GFP accumulation in the Δ*Mab_2172* mutant strain relative to either the parental WT or the Δ*Mab_2170* strains consistent with the predicted role for Mab_2172 in destruction of pup-tagged substrates (Figure 4D and 4E).

Addition of oxidative stress with cumene hydroperoxide (CHP) and nitrosative stress with the nitrogen donor diethylenetriamine NONOate to cultures of *M. abscessus* revealed heightened sensitivity to *in vitro* stress in the Δ*Mab_2170* and Δ*Mab_2172* mutant strains relative to the parental WT strain (Figure 4F and 4G). The increased susceptibility to stress was not seen after addition of the DNA alkylating agent methyl methanesulfonate (MMS) demonstrating specificity of proteasome function to repairing or adapting to damage within non-DNA cellular components (Supplementary Figure 3C).

### The *Mab_3060c* locus provides resilience to DNA damage

The *Mab_3060c* locus was also significantly depleted in the Sullivan *et al.* airway epithelial cell study and sub-significantly decreased in the Ross *et al.* mouse thigh infection models (Figure 2D). The *Mab_3060c* gene is homologous to the *M. tuberculosis recA* gene encoding Recombinase A, a single stranded DNA-binding protein involved in DNA repair (Supplementary Figure 4A). We made a targeted insertion mutant of *Mab_3060c* (Supplementary Figure 4B-C), and found no defect in *in vitro* growth consistent with our *in vitro* Tnseq results (Figure 5A). The *ΔMab_3060c* mutant was attenuated in THP-1 and zebrafish embryo mono infection, and adult zebrafish competition infection assays (Figure 5B-D).

**Figure 5:**
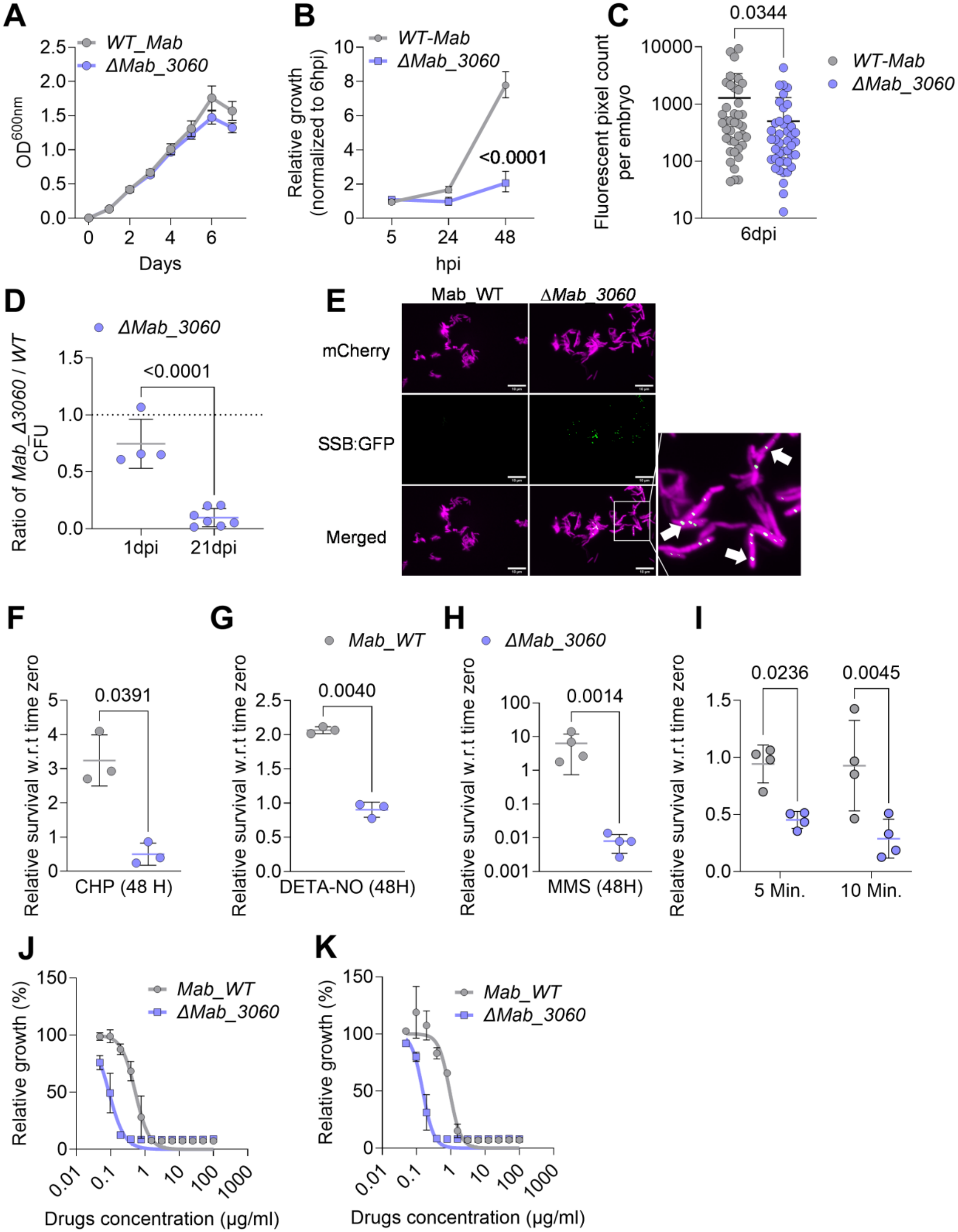
The DNA binding protein Mab_3060c is required for *M. abscessus* growth under immune pressure and resilience against DNA-targeted therapies A. Growth of wild-type (WT) and *ΔMab_3060c* strains in 7H9 measured by optical density at 600 nm (OD₆₀₀). B. Relative intracellular growth of *M. abscessus* in THP-1 cells relative to the intracellular bacterial load at 6 hours post infection (hpi). Data points are averages of technical replicates of a representative experiment. C. Estimation of *M. abscessus* burden in zebrafish embryos by fluorescent pixel count at 6 days post infection (dpi). Each point represents one embryo, data is representative of three biological replicates. D. Relative proportions of WT and *ΔMab_3060c M. abscessus* in an adult zebrafish competition assay. Each point represents the relative ratio of bacterial colony forming units (CFU) recovered from a single animal at either 1 or 21 days post infection (dpi). E. Representative constitutive mCherry fluorescence (magenta), SSB-GFP GFP fluorescence (green), and merged images of liquid *M. abscessus* cultures. Arrows indicate GFP signal inside bacteria. F. Relative survival of liquid *M. abscessus* cultures following 48 hours of *in vitro* oxidative stress with cumene hydroperoxide (CHP). G. Relative survival of liquid *M. abscessus* cultures following 48 hours of *in vitro* nitrosative stress with DETA-NONOate. H. Relative survival of liquid *M. abscessus* cultures following 48 hours of *in vitro* DNA alkylation stress with methyl methanesulfonate (MMS). I. Relative survival of liquid *M. abscessus* cultures at 48 hours of culture after *in vitro* DNA damage stress by 5 or 10 minute UV radiation pulse. J. Relative growth of *M. abscessus* across 2-fold serial dilutions of moxifloxacin. Regression curve analysis minimum inhibitory concentration (MIC) WT = 1.5 μg/ml, *ΔMab_3060c* = 0.4 μg/ml. K. Relative growth of *M. abscessus* across 2-fold serial dilutions of ciprofloxacin. Regression curve analysis minimum inhibitory concentration (MIC) WT = 3.5 μg/ml, *ΔMab_3060c* = 0.4 μg/ml. WT and *ΔMab_3060c* are data are colourised in gray and blue respectively. Error bars indicate standard deviation. One representative experiment of three biological replicates is shown for zebrafish infection experiments. Statistical comparisons were performed using two-way ANOVA (B) and unpaired *t*-tests (D, F-I). P values are shown above the corresponding comparisons.

RecA competes for single stranded DNA binding sites with the protein Single Stranded DNA-Binding Protein (SSB) (41). To visualise this interaction in *M. abscessus* we introduced the pCherry3/SSB-GFP plasmid encoding constitutive mCherry expression through smyc′::mCherry and SSB-GFP expression driven by a fragment of the *M. tuberculosis ssb* promoter region (42). We confirmed differential accumulation of SSB-GFP signal in the *ΔMab_3060c* mutant strain by microscopy (Figure 5E).

The *ΔMab_3060c* mutant was more sensitive to *in vitro* oxidative stress with CHP and nitrosative stress with the nitrogen donor DETA-NONOate than the parental strain (Figure 5F and 5G). In contrast to the proteasome mutants, the *ΔMab_3060c* mutant was more sensitive to DNA damage stress induced by MMS than the parental strain (Figure 5H).

To more precisely target DNA we irradiated the parental strain and the *ΔMab_3060c* mutant with ultraviolet light and outgrew the bacteria in broth culture. The *ΔMab_3060c* mutant grew significantly slower than the parental WT demonstrating specific sensitivity to DNA damage (Figure 5I).

We reasoned that the *ΔMab_3060c* mutant would be more susceptible to the fluoroquinolone antibiotics ciprofloxacin and moxifloxacin that cause DNA damage through inhibition of bacterial topoisomerase enzymes. The *ΔMab_3060c* mutant was more susceptible to both antibiotics with approximately a 1 Log10 reduction in MIC50 from about 1 µg/ml to 0.1 µg/ml (Figure 5J and 5K).

## Discussion

We identified 43 *in vivo* essential genes by Tnseq and validated two genes in independent biological pathways as advantageous for surviving host colonisation stress. We observed signals for *in vivo* essentially of the ESX-3 secretion system consistent with extensive literature highlighting this as the main virulence effector of *M. abscessus* across infection models. Our validation data demonstrates that the *M. abscessus* 20S proteasome and recA-mediated DNA repair system are required for adaptation to colonisation of the host and surviving macrophage control.

Comparing our *in vivo* essential gene list to the published work by Sullivan *et al.* and Ross *et al.* highlights the uniqueness of each model as a screening platform for *in vivo M. abscessus* gene essentiality (31, 32). Our model examined the ability of *M. abscessus* to survive host immune selective pressure for 4 weeks. Previous studies were limited to 2 days in air-liquid interface cell culture model and 3 days in the mouse thigh abscess model (31, 32). During this window we have previously observed the formation of necrotic granulomas, a requirement for T cell containment, and detrimental infection-induced vascular pathologies (6, 37). The majority of hits from each study were unique to the platform used demonstrating the importance of selection stress in each infection platform as there was good correlation between log2FC insertion counts between the input libraries of our study and Ross *et al.* (Figure 1D). These observations suggest the distributions of Tnseq screen hits are potentially more driven by adaptation to the availability of growth nutrients *in vivo* than selection by immune pressure. Indeed Tnseq screens in *M. tuberculosis* performed across carbon sources consistently identify considerable crossover with *in vivo* mouse infection-essential gene sets demonstrating the importance of metabolic adaptation across Tnseq methodologies (43).

While the overlap in total *in vivo* essential gene lists was proportional between the three studies (Figure 2C), the greatest correlations in log2FC insertion counts among the subset of 43 zebrafish-essential genes was seen across the Sullivan *et al.* to Ross *et al.* studies suggesting the airway epithelium and mouse thigh infection models share more selective pressures than with the adult zebrafish infection model. This finding runs counter to a prediction that the lack of immune cells in the airway epithelium infection model would be a strong determinant of study similarity. The analyses suggest shared features of infection protocol such as temperature, 37°C culture/mouse core temperature compared to 28°C zebrafish tank ambient temperature, and length of infection, 3 days in the cell culture and mouse systems compared to 4 weeks for the zebrafish system, are the strongest determinants of selection across *M. abscessus* infection Tnseq experiments. The adult zebrafish-*M. abscessus* infection model presents an attractive model to further examine these parameters as it is amenable to growth in warmer temperatures closer to human airway temperatures, and has a high and sustained bacterial carrying capacity to facilitate the steps of selection and subsequent outgrowth. The ability to raise adult zebrafish with depleted immune cell subsets, such as macrophages and T cells, and cytokine signalling will further facilitate investigation the role of host immunity in directing *M. abscessus in vivo* gene essentiality (6, 44).

Our data confirms, that as for *M. tuberculosis*, the *M. abscessus* 20S proteasome is dispensable for short term axenic culture but becomes essential under host immune stress (45, 46). As *M. abscessus* is classically associated with undulating multiyear infections, our data suggest inhibition of the 20S proteasome will potentiate many of our existing therapeutics that cause intracellular damage. While the mycobacterial caseinolytic protease (Clp) has been targeted in both *M. tuberculosis* and *M. abscessus* (47, 48), our data provides rationale for therapeutic targeting of the *M. abscessus* 20S proteasome (49).

We found the predicted *M. abscessus* depuplysase gene *Mab_2170* was detected as an *in vivo* essential gene by Tnseq, and the targeted mutant was less virulent in the adult zebrafish competition assay and more susceptible to *in vitro* stressors. Consistent with these observations, the *M. tuberculosis* ortholog of *Mab_2170*, encoded by the *dop* gene, is protective against *in vitro* nitrosative stress and immune pressure during chronic mouse infection experiments (46, 50). However, the *M. abscessus* targeted mutant *Mab_2170* was not less virulent in macrophage or zebrafish embryo acute infection experiments. We hypothesise this experimental result mismatch is caused by weaker immune selection pressure being exerted over the short timeframe of *in vitro* macrophage and zebrafish embryo infection assays, where the rapid growth of *M. abscessus* likely limits the deployment of full anti-mycobacterial effector function compared to multiweek *M. tuberculosis* and adult zebrafish-*M. abscessus* experiments.

A contemporary study of *M. abscessus* homologous recombination machinery-mediated resistance to fluoroquinolones supports our findings that Mab_3060c (RecA) is a potential target for sensitising *M. abscessus* to fluoroquinolones (51). Similar to the contemporary study by Wang *et al.*, which describes reduced systemic dissemination of pulmonary *M. abscessus* in the absence of Mab_3060c (RecA) (51), our macrophage and zebrafish infection data confirms Mab_3060c (RecA) is necessary for *M. abscessus* to resist host innate immune cell-mediated containment.

Consistent with the role for *M. tuberculosis* RecA in protection from UV-induced DNA damage (52), we found a conserved role for *Mab_3060c* in protecting *M. abscessus* from DNA-targeting stress. However, contrary to previous studies of *M. tuberculosis* RecA (52, 53)], our data show *Mab_3060c* is necessary for protection against nitrosative, oxidative, and macrophage-induced stress suggesting either a heightened vulnerability of *M. abscessus* DNA to nitrosative and oxidative stress or additional non-DNA repair functions of Mab_3060c compared to *M. tuberculosis*. This finding that was surprising as the multispecies competitive environmental reservoir of non-tuberculous mycobacteria such as *M. abscessus* is usually associated with redundant resilience pathways to overcome antibiotic stress.

Our successful use of zebrafish embryos and THP-1 macrophages to validate the reduced virulence of *Mab_2172* and *Mab_3060c* mutants suggest that innate immune cells, probably macrophages, were the dominant source of immune pressure exerted during our initial screen. While we focused correlative analyses on known virulence pathways such as ESX-3 and selected hits that were concordant with Ross *et al*. and Sullivan *et al.*, it is possible that more interesting biology remains to be discovered in the discordant genes that were depleted in our study, suggesting essentiality or growth disadvantage, but enriched in the Ross *et al*. and Sullivan *et al.* datasets, suggesting the knockout provides a growth advantage.

We confirmed the importance of the ESX-3 secretion system in our zebrafish-*M. abscessus* model, detecting *Mab_2224c (eccE3)* and *Mab_2225c (mycP3)* as *in vivo*-essential genes (11–15). We hypothesise that the relatively non-invasive nature of the adult zebrafish-smooth morphotype *M. abscessus* used in our screen may select for macrophage-interacting virulence factors at the expense of granuloma/abscess-forming virulence factors (6). Although we expected to observe growth enhancing hits in glycopeptidolipid synthesis genes that would confer a hyper inflammatory rough colony morphotype in the zebrafish-*M. abscessus* infection system (6, 54), we did not detect any growth advantage hits. The zebrafish is uniquely amenable to future experiments with rough morphotype *M. abscessus*, which more readily forms chronic necrotic lesions in the host, to identify the *M. abscessus* genes required for the liquefaction of host tissue that are likely to be associated with rapidly progressing fibrocavitary pulmonary disease.

### Limitations

The most important limitation of our study is that the level of saturation in our input library (∼30%) was significantly below the levels achieved in contemporary studies. The effect of our lower saturation level is seen in the lower number of *in vitro* essential genes (Figure 1) and will almost certainly have reduced the statistical power of the *in vivo* essentiality experiment (Figure 2). While the loss of power is unlikely to create false positives in our dataset, there are likely more than 43 *M. abscessus in vivo* essential genes in the zebrafish-*M. abscessus* infection model that remain to be discovered in future iterations of the screen.

Validation of Tn insertion screen by insertional mutagenesis rather than label free deletion created the possibility that attenuated virulence phenotypes are due to altered expression of downstream genes rather than removal of targeted gene. We think this explanation is unlikely in the case of the *Mab_2172* (*prcB*) phenotype as any upregulation of *Mab_2173* (*prcA*) did not correspond with recovery of proteasome function as measured by the pup-gfp degradation assay. In the case of *Mab_3060c* (*recA*) the gene is located on the complementary strand and the downstream gene *Mab_3061c* is also located on the complementary strand not predicted to function in DNA repair.

## Methods

### Bacterial strains and culture conditions

*M. abscessus* subsp. *abscessus* ATCC 19977 (CIP 104536ᵀ), a smooth morphotype laboratory reference strain, and *M. smegmatis* mc²155 were used in this study. *E. coli* DH5α (NEB, C2987H) was used for molecular cloning.

Liquid cultures of *M. abscessus* were grown at 37°C with 200 RPM shaking in Difco Middlebrook 7H9 broth (BD, 271310) supplemented with 0.2% glycerol, 0.05% Tween 80, and 10% OADC (oleic acid, albumin, dextrose, and catalase; BD, 212351) (Complete media) unless otherwise specified.

Solid cultures of *M. abscessus* were grown at 37°C on Middlebrook 7H10 agar (BD, 262710) supplemented with 10% OADC and 0.2% glycerol unless otherwise specified. When required, antibiotics were used at the following concentrations: kanamycin (Sigma, K1377), 150 μg/mL for *M. abscessus* and 50 μg/mL for *E. coli*; hygromycin (Nacalai Tesque, AS-09287-84), 500 μg/mL for *M. abscessus* and 300 μg/mL for *E. coli*; and zeocin (InvivoGen, ant-zn-1), 100 μg/mL.

### Phage amplification and transposon-library generation

The temperature sensitive Himar-1 transposon delivery phage phDB36, which carries a zeocin resistance cassette, was amplified in *M. smegmatis* at 30°C to a titer of approximately 10¹¹ PFU for transposon library preparation. Briefly, an *M. smegmatis* culture in the logarithmic growth phase (OD₆₀₀ = 0.8) was washed twice with MP buffer (50 mM Tris-HCl, pH 7.5, 150 mM NaCl, 10 mM MgSO₄, and 2 mM CaCl₂) and mixed with bacteriophage phDB36. The resulting suspension was mixed with 0.6% (w/v) Bacto-agar and poured onto 7H10 agar plates. The plates were incubated at 30°C for 3 days to allow plaque formation. Subsequently, MP buffer was added to the plates, followed by incubation at room temperature for 6 hours with gentle shaking on a rocker. The buffer containing the phage was then collected and passed through a 0.2-µm filter to remove bacterial cells. The resulting phage suspension was stored at 4°C for subsequent transduction.

*M. abscessus* ATCC 19977 was grown to an OD₆₀₀ of 0.8 and washed twice with MP buffer to remove the culture medium. A total of ∼1 × 10¹⁰ CFU was resuspended in 20 mL of MP buffer and transduced with 1 × 10¹¹ PFU of phDB36 by incubation at 37°C for 3 h. After incubation, the transduced cells were collected by centrifuge, washed in MP buffer, pelleted and resuspended in 7H9 OADC with no tween. Glycerol was added to a final concentration of 20% (v/v) prior to storage at -80°C.

To examine *in vitro* essentiality and generate the input library for *in vivo* experiments, 15,000 CFU of transduced cells were plated on 150 × 20 mm plates containing 60 mL of 7H10 with zeocin selection. Following 5 days of incubation at 37°C, colonies were scraped from the agar surface and resuspended in 7H9 media OADC with no tween. Glycerol was added to a final concentration of 20% (v/v) prior to storage at -80°C in 1 mL aliquots for subsequent use as the input in *in vivo* experiments.

### Library sequencing

We thawed two 1 mL tubes and processed for DNA isolation to define the insertions in our input library according to the published protocol (19). Bacterial cells were resuspended in 0.1 M TE buffer and treated with lysozyme (100 µg/mL) for 16 h. Subsequently, SDS (10%) and proteinase K (20 µg/mL) were added to the suspension, followed by incubation at 56°C for 4 h to facilitate cell lysis and protein digestion. An equal volume of phenol: chloroform alcohol (25:24:1) (TFS: 15593031) was added to the suspension, and the tubes were gently mixed to ensure thorough extraction. The samples were centrifuged at 10000 g for 10 min to separate the aqueous and organic phases. The upper aqueous phase was carefully transferred to a fresh tube. An equal volume of phenol:chloroform alcohol (25:24:1) was added again, and the phase separation step was repeated. To remove residual phenol, an equal volume of chloroform was added to the recovered aqueous phase, followed by gentle mixing and centrifugation. This step was repeated once. DNA was precipitated by adding an equal volume of isopropanol and incubating the samples at −20°C for 5–6 h. The samples were then centrifuged to pellet the DNA. The resulting DNA pellet was washed twice with 75% ethanol, air-dried and resuspended in nuclease-free water for subsequent experiments. The isolated DNA was digested with MmeI for 1 h at 37°C, blunted using T4 DNA polymerase, and ligated overnight by T4 DNA ligase. Transposon specific CS1 /CS2 primers were used to amplify the transposon genome junctions (Supplementary File 3). The PCR product size was assessed by gel electrophoresis, and the gel purified product was submitted for Illumina library preparation and PCR-free Novaseq PE150 sequencing with (3.1G) 620x raw sequencing coverage (Novogene).

### Insertion site analysis

Raw paired end sequencing reads from the *in vitro* and *in vivo* transposon libraries were processed using custom C++ scripts for junction extraction and mapping, followed by Python scripts for read pair collapsing and count aggregation. FASTQ record structure and mate identifiers were checked. Primer sequence, 5′-GTGGCCGAGGAGCAGGACTGAT-3′, was removed only when it matched exactly at the beginning of a raw read. Read1 was examined in its sequenced orientation, whereas Read2 was reverse complemented before junction detection. Reads were searched for an exact match to the 27-nucleotide transposon inverted-repeat sequence, 5′-AGACCGGGGACTTATCATCCAACCTGT-3′. Junction extraction required at least 28 nucleotides immediately downstream of the repeat, beginning with TA. The first 26 downstream nucleotides were retained, and the first 14 nucleotides TA followed by 12 putative genomic bases.

Reference TA sites were enumerated on the Mycobacterium abscessus ATCC 19977 chromosome and plasmid sequences, NC_010397.1 and NC_010394.1, respectively. Junction queries were compared with strand-specific reference sequences at these sites. Exact matches were preferred, within the twelve base genomic flanks while requiring an exact TA dinucleotide. sequence matching multiple TA sites at the best mismatch level were excluded. Uniquely mapped reads were grouped by library and original read-pair identifier. Each accepted pair contributed one count when its mapped reads supported a single TA site without conflicting strand assignments; pairs supporting different sites or conflicting strands were excluded. Pairs with only one uniquely mapped mate were retained. Counts from both orientations were summed at each physical TA coordinate, and chromosome WIG count tracks included all reference TA positions for downstream analysis.

Gene essentiality was inferred using the hidden Markov model (HMM) implemented in TRANSIT (version 3.3.10.post1) (55). The N1 library chromosomal insertion count track (WIG file) and the ATCC 19977 annotation file were used as inputs. Counts were normalized using the total trimmed read-count (TTR) method, gene-level calls were reported in four categories: essential (ES), growth defect (GD), nonessential (NE), and growth advantage (GA).

Chromosomal TA site insertion counts from the Smooth M. abscessus Tn-library inoculum control were compared with those from seven in vivo libraries (TnInvivo1–7) using TRANSIT site-restricted resampling and the ATCC 19977 annotation file. After TTR normalization, counts were permuted among libraries independently at each TA coordinate to generate a null distribution for the difference in mean insertion counts between conditions for each gene. The analysis allowed up to 10,000 permutations per gene. Zero count sites were retained. No LOESS correction, additional terminal trimming was applied, and the log₂ foldchange pseudocount was set to zero. Genes with an adjusted P value <0.05 were classified as depleted or enriched in vivo according to whether the log₂ fold change relative to Smooth *M. abscessus* Tn-library was negative or positive, respectively.

### Adult zebrafish transposon-library infection

Adult AB wild-type zebrafish were used for *in vivo* transposon library infection under A*STAR IACUC approval 221694. A transposon mutant pool containing 2 × 10⁶ CFU was injected into the peritoneal cavity of each fish. Fish were maintained at 28°C for 4 weeks in a recirculating system with a 14 hour light, 10 hour dark automated light cycle. Animals were euthanized by tricaine/MS-222 anaesthetic overdose at 4 weeks post infection (wpi). The fish were homogenized in 1ml PBS, and 150 μL of homogenate was plated per 150 × 20 mm 7H10 + zeocin plate. Plates were incubated for 4 days at 37°C. Colonies were scraped, and samples were processed for DNA isolation and library sequencing.

### Targeted mutagenesis

Targeted mutagenesis was performed using the ORBIT (oligonucleotide-mediated recombineering followed by Bxb1 integrase targeting) approach (56). The plasmids PKM461 (Addgene plasmid # 108320; http://n2t.net/addgene:108320; RRID:Addgene_108320) and pKM496 (deletions) Zeo (Addgene plasmid # 109301; http://n2t.net/addgene:109301; RRID:Addgene_109301) were a gift from Kenan Murphy.

We further engineered the pKM496 (deletions) Zeo plasmid to include the msp12:TdTomato payload to create the pKM496/msp12:tdtomato/zeo plasmid. Briefly, vector backbone was amplified from pKM496 using the primers pKMzeoF and pKMzeoR (Supplementary File 3), with Q5 Hot Start DNA Polymerase. The msp12 promoter–tdTomato expression cassette (2,083 bp) was amplified from the pTEC27 plasmid (Addgene plasmid # 30182, RRID:Addgene_30182; http://n2t.net/addgene:30182, a gift from Lalita Ramakrishnan (57)) using the primers tomF and tomR. Primers were designed using SnapGene version 9.0.0, with overlapping sequences incorporated to facilitate Gibson assembly (Supplementary File 3). The amplified vector backbone and msp12 promoter–tdTomato cassette were assembled using NEBuilder HiFi DNA Assembly Master Mix (NEB, E2621), following the manufacturer’s instructions. The resulting construct was verified by Sanger sequencing. This construct delivered a single chromosomal fluorophore that facilitated fluorescent screening of insertion mutants and downstream live imaging assays.

The Bxb1-encoding plasmid pKM461 was electroporated into the wild-type *M. abscessus* and selected on 7H10 containing kanamycin to make integrase-competent *M. abscessus* cells.

Transformants were grown in 7H9 containing kanamycin to an OD₆₀₀ of 0.6 and induced with 1 μg/mL ATc anhydrotetracycline (ATc) for 16 h. The pKM496/msp12:tdtomato/zeo plasmid together with the gene-targeting oligonucleotides were then electroporated into the competent host cells to affect gene targeting/insertion (Supplementary File 3).

Cultures were recovered overnight with shaking in 7H9 broth, and plated on 7H10 agar containing zeocin and incubated temperature and time. Colonies were screened for the intended genetic modification by PCR using pKM496 zeocin vector-specific and gene specific primers (Supplementary File 3). Mutations were also assessed by whole-genome sequencing (WGS).

A parental WT strain single copy fluorescence strain was generated to facilitate fluorescence comparison to mutant strains with the pST-Ki integrated plasmid (Addgene plasmid # 44563: http://n2t.net/addgene:44563; RRID:Addgene_44563) a gift from Vinay Nandicoori. Briefly, pSmyc promoter was removed using primer pST-Ki Vec F/R, briefly, backbone of pST-Ki plasmid was amplified removing pSmyc promoter and msp12:tdtomato 2143 bp amplicon was amplified using primers pSTKi_msp12 tdTomato F/R. PST-Ki backbone and msp12td:tomato overlapping sequences were assembled using NEBuilder HiFi DNA Assembly Master Mix (NEB, E2621), following the manufacturer’s instructions. The final construct was verified by Sanger sequencing.

### Macrophage infection assay

THP-1 cells (ATCC, TIB-202) were seeded in 96-well plates at 7 × 10⁴ cells per well in RPMI 1640 medium with GlutaMAX Supplement (Gibco, 61870036), supplemented with 10% HyClone Characterized fetal bovine serum (FBS; Cytiva, SH30071.03HI) and 100 nM phorbol 12-myristate 13-acetate (PMA; Sigma-Aldrich, P1585) to induce cell differentiation. Cells were incubated at 37°C with 5% CO₂ for 24 h. The supernatant was removed, complete medium without PMA was added, and cells were incubated for a further 18 h.

Differentiated THP-1 cells were infected with *M. abscessus* at a multiplicity of infection (MOI) of 5 for 3 h. Cells were washed with warmed PBS (Gibco, 20012027); extracellular bacteria were killed by incubating the cells with 250 µg/mL amikacin (Sigma-Aldrich, A1774) in complete medium for 60–90 min. Cells were either lysed immediately or incubated at 37°C with 5% CO₂ for a further 24 or 48 h. Lysis was performed with 0.1% Triton X-100 (Bio Basic, TB0198) in PBS for 10 min at room temperature. Lysates were serially diluted in PBS and plated on 7H10 agar for CFU enumeration.

### Zebrafish embryo infection assay

Fluorescently labelled WT and KO strains were grown in 7H9 broth supplemented with appropriate antibiotic, kanamycin or zeocin. Single cell bacterial suspensions were prepared as described previously (58). Briefly, cultures grown to an OD₆₀₀ of 0.8 were passed through a 27-gauge needle to reduce clumping and stored at −80°C in 7H9 OADC with no tween.

Zebrafish embryos were raised in E3 media supplemented with 1-Phenyl-2-thiourea (PTU) to inhibit pigmentation. Two day post fertilisation embryos were microinjected with *M. abscessus* into the vascular nexus at the dorsal aorta and posterior caudal vein (58). At 6 days post infection, embryos were mounted in methylcellulose and imaged using an inverted Nikon Eclipse Ti2 microscope. Bacterial burden was quantified by fluorescent pixel count in FIJI (ImageJ) (58).

### Adult zebrafish fitness assay

Differentially fluorescent WT or knockout *M. abscessus* strains were mixed at 1:1 ratio injected into the peritoneal cavity of adult zebrafish using a 31-gauge needle, total volume 10 μl, 10⁴ CFU of each strain. Infected fish were maintained in an aquarium system at 28°C and pH 7.4, with a conductivity of 750 μS, under a 14 h light/10 h dark cycle and fed daily. At 21 dpi, fish were euthanized and homogenized by bead beating in PBS. Homogenates were serially diluted and plated for CFU enumeration, and plates were incubated at 37°C for 4 days.

### Reporter plasmid strains

WT and insertional mutant *M. abscessus* cultures were prepared for electroporation by growth in 7H9 to an OD₆₀₀ of 0.8, harvested by centrifugation, and washed twice with 10% glycerol, followed by a final wash with glycerol containing 0.01% Tween 80. Following electroporation, cells were plated on 7H10 agar containing the selection antibiotics and grown at 37°C.

The pMN402-pup-GFPhis vector, a kind gift from Heran Darwin (40), was electroporated into the parental *M. abscessus* strain, *Δ Mab_2170* and *Δ Mab_2172* knockout strains. Transformants were selected on hygromycin-containing medium. Selected colonies were grown in 7H9 broth supplemented with hygromycin to an OD₆₀₀ of 0.6, then streaked onto 7H10 agar containing hygromycin. Colonies were imaged using a Nikon SMZ25 stereomicroscope. To quantify GFP fluorescence, 200 μL of bacterial culture at an OD₆₀₀ of approximately 0.2 was transferred to a black, clear-bottom 96-well plate. Fluorescence was measured at an excitation wavelength of 480 nm and an emission wavelength of 514 nm using a Tecan Infinite 200 Pro multimode reader. Fluorescence values were normalized to OD₆₀₀.

The SSB-GFP, smyc′::mCherry plasmid, a kind gift from David G. Russell (42), was electroporated into Mab_WT and *Δ Mab_3060c* strains. Transformants were selected on hygromycin-containing medium. Selected colonies were grown in 7H9 broth supplemented with hygromycin. A 100 μL aliquot of culture was spread onto a slide and allowed to dry. SSB-GFP fluorescence was visualized using a Nikon Eclipse Ni upright fluorescence microscope.

### *In vitro* stress exposures

WT and insertional mutant *M. abscessus* strains were grown to an OD₆₀₀ of 0.8 and washed with PBS. Cultures were adjusted to an OD₆₀₀ of 0.2 in 7H9 and exposed to chemical stressors for 48 hours. For oxidative stress, cultures were treated with 100 μM cumene hydroperoxide (CHP). Nitrosative stress was induced using 250 μM DETA NONOate. DNA alkylation stress was induced using methyl methanesulfonate (MMS) at 0.012% (v/v). For UV treatment, 0.2 OD₆₀₀ cultures were transferred in 90 × 155mm petri-plate and exposed to UV radiation at 245nm using a CL-1000 UV crosslinker (UVP/Jelight) for the indicated timepoints. Growth was assessed by serially dilution of bacterial cultures and subsequent plating on 7H10 agar plates for CFU enumeration.

### Drug susceptibility testing

The antibiotic susceptibility profiles of WT and KO strains were determined using a broth microdilution assay. Amikacin, clarithromycin, linezolid, meropenem, moxifloxacin, and ciprofloxacin were added and serially diluted two fold across 96 well plates. Bacterial cultures were grown to an OD₆₀₀ of 0.6, washed with PBS. This bacterial suspension was diluted in 7H9 medium to a final OD₆₀₀ of 0.0005 and added to the antibiotic containing wells. Plates were incubated at 37°C for 3 days in a humidified static incubator. Growth was assessed by measuring OD₆₀₀ on day 3 using a multimode plate reader, and MIC values were assessed from the OD₆₀₀ measurements.

### Statistical analysis

Quantitative data were analysed using GraphPad Prism. Unless otherwise stated in the figure legends, data represent three independent biological replicates. Error bars indicate the standard deviation.

## Data availability

Transposon insertion reads *in vitro* and *in vivo* are deposited in NCBI SRA Bioproject PRJNA1582461. Publicly available data was used in this study from NCBI SRA Bioproject Wee *et al.* PRJNA1267787 RNAseq, Ross *et al.* PRJNA1190882 Tnseq, Sullivan *et al*. PRJNA902827 Tnseq.

## Acknowledgements

This study was funded by the Singapore Ministry of Health’s National Medical Research Council under its Individual Research Grant scheme (OFIRG22jul-0081) to S.H.O, the Singapore Communicable Diseases Agency under its Catalyst Grant scheme (CAG-FY2025-003) to M.P..

The authors thank the A*STAR IMCB Aquarium Platform for expert zebrafish husbandry, Marco Vignuzzi for providing the computers used to process Tnseq data, members of A*STAR ID Labs and the SG BUG community for discussion.

## Author contributions statement

MP performed the *in vitro* experiments and *in vivo* validation experiments and created the associated visualizations. DW performed most of the *in vivo* zebrafish infection validation experiments. DMC performed the macrophage infection validation experiments. QDT analysed sequencing data. MF and DB created transposon mutagenesis tools. SHO conceived the study, performed some of the *in vivo* experiments, created some of the visualisations, and wrote the manuscript.

## Extended Data

Supplementary File 1: Analyses of *in vitro* essentiality

Sheet 1. Output of TRANSIT-HMM analysis listing insertions recovered in the N1 library on 7H10 agar supplemented with OADC and zeocin.

Sheet 2. Side by side comparison of the TRANSIT-HMM analyses of the N1 library, Rifat 2021, and Ross 2025.

Sheet 3. Lists of locus tags extracted from Akusobi 2022, Rifat 2021, and Ross 2025 studies. Sheet 4. Summary statistics of comparisons of N1 library with published Tnseq libraries.

Supplementary File 2: Analyses of *in vivo* essentiality

Sheet 1. Output of resampling analysis of TRANSIT listing insertions recovered in the N1 library following inoculation into adult zebrafish and recovery on 7H10 agar supplemented with OADC and zeocin.

Sheet 2. Concordance analysis of the 43 zebrafish-essential genes across all statistically significant hits from unsaturated screens by Dubois 2018 and Laecina 2018, and from saturated screens by Sullivan 2023 and Ross 2025.

Sheet 3. Summary of concordance analysis of the 43 zebrafish-essential genes with only statistically significant hits from the Sullivan 2023 and Ross 2025 studies.

Sheet 4. Concordance analysis of only the 43 zebrafish-essential genes across the Sullivan 2023 and Ross 2025 studies, used to generate visualisation in Figure 2D.

Supplementary File 3: Oligonucleotides used in this study Sheet 1. Transposon insertion site amplification primers.

Sheet 2. Primers used to engineer the pKM496 deletion plasmid. Sheet 3. Gene-targeting oligonucleotides used in ORBIT mutagenesis.

---

**Supplementary Figure 1:**
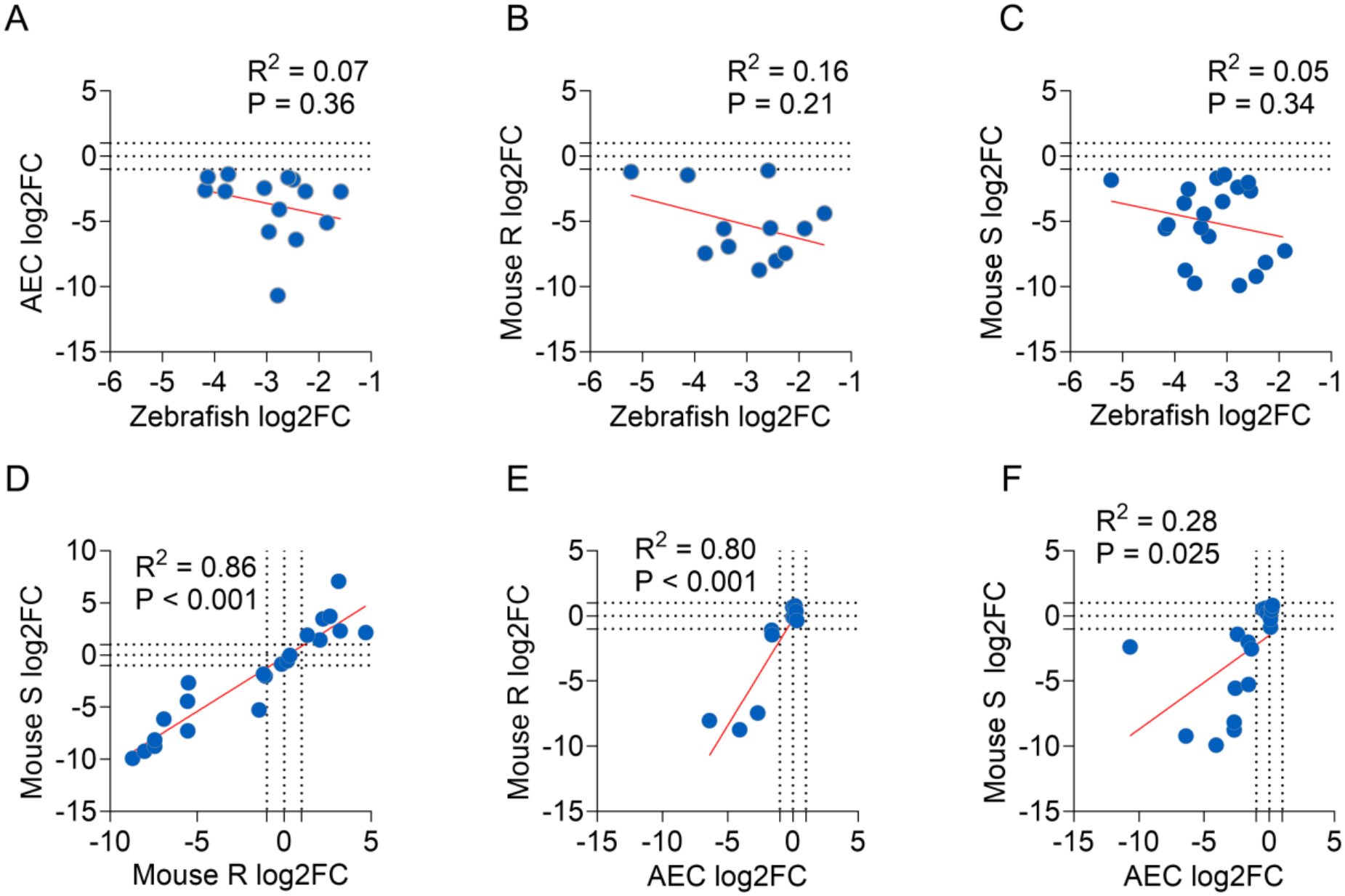
Correlation plots of zebrafish-essential genes concordant with published studies A. Correlation plot of the log2FC values of the concordant zebrafish-essential genes between our zebrafish study and the Sullivan 2023 airway epithelial cell study (AEC). Statistics are derived from a linear regression. B. Correlation plot of the log2FC values of the concordant zebrafish-essential genes between our zebrafish study and the Ross 2025 rough *M. abscessus* mouse thigh infection model (R). Statistics are derived from a linear regression. C. Correlation plot of the log2FC values of the concordant zebrafish-essential genes between our zebrafish study and the Ross 2025 smooth *M. abscessus* mouse thigh infection model (S). Statistics are derived from a linear regression. D. Correlation plot of the log2FC values of the concordant zebrafish-essential genes between the Ross 2025 rough (R) and smooth (S) *M. abscessus* mouse thigh infection models. Statistics are derived from a linear regression. E. Correlation plot of the log2FC values of the concordant zebrafish-essential genes between the Sullivan 2023 airway epithelial cell study (AEC) and the Ross 2025 rough *M. abscessus* mouse thigh infection model (R). Statistics are derived from a linear regression. F. Correlation plot of the log2FC values of the concordant zebrafish-essential genes between the Sullivan 2023 airway epithelial cell study (AEC) and the Ross 2025 smooth *M. abscessus* mouse thigh infection model (S). Statistics are derived from a linear regression.

**Supplementary Figure 2:**
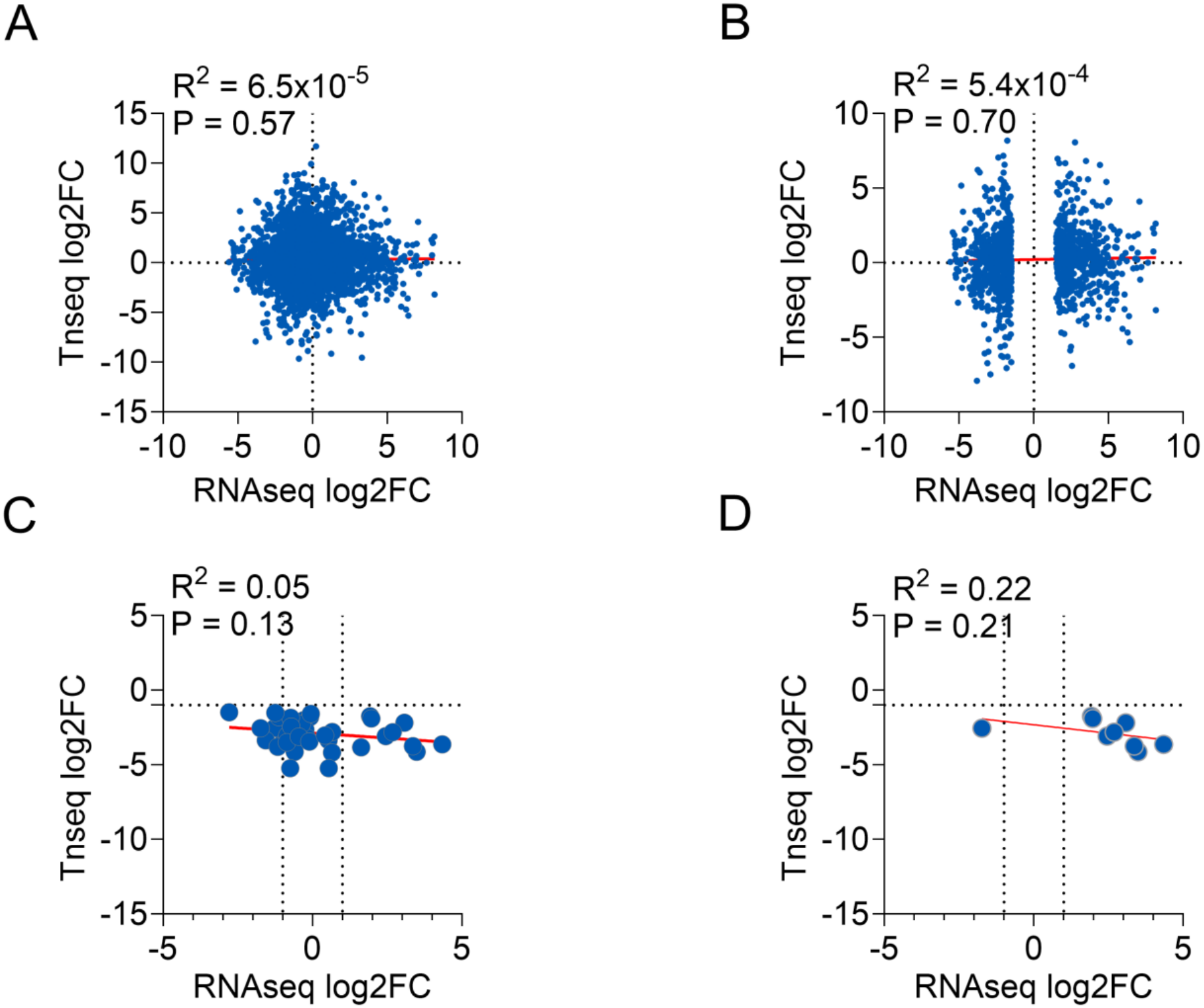
Correlation analyses between *M. abscessus* transcriptional adaptation to zebrafish embryo infection and *M. abscessus* gene essentiality in adult zebrafish A. Correlation plot of the log2FC values from axenic culture to zebrafish infection models of from Wee 2025 and Tnseq insertions from this study for the 4920 genes with corresponding locus tags between studies. B. Correlation plot of the log2FC values from axenic culture to zebrafish infection models of from Wee 2025 and Tnseq insertions from this study for the 1300 differentially expressed genes identified in Wee 2025. C. Correlation plot of the log2FC values from axenic culture to zebrafish infection models of from Wee 2025 and Tnseq insertions from this study for the 43 zebrafish-essential genes identified in this study. D. Correlation plot of the log2FC values from axenic culture to zebrafish infection models of from Wee 2025 and Tnseq insertions from this study for the 10 zebrafish-essential genes from this study that were also identified as differentially expressed in Wee 2025.

**Supplementary Figure 3:**
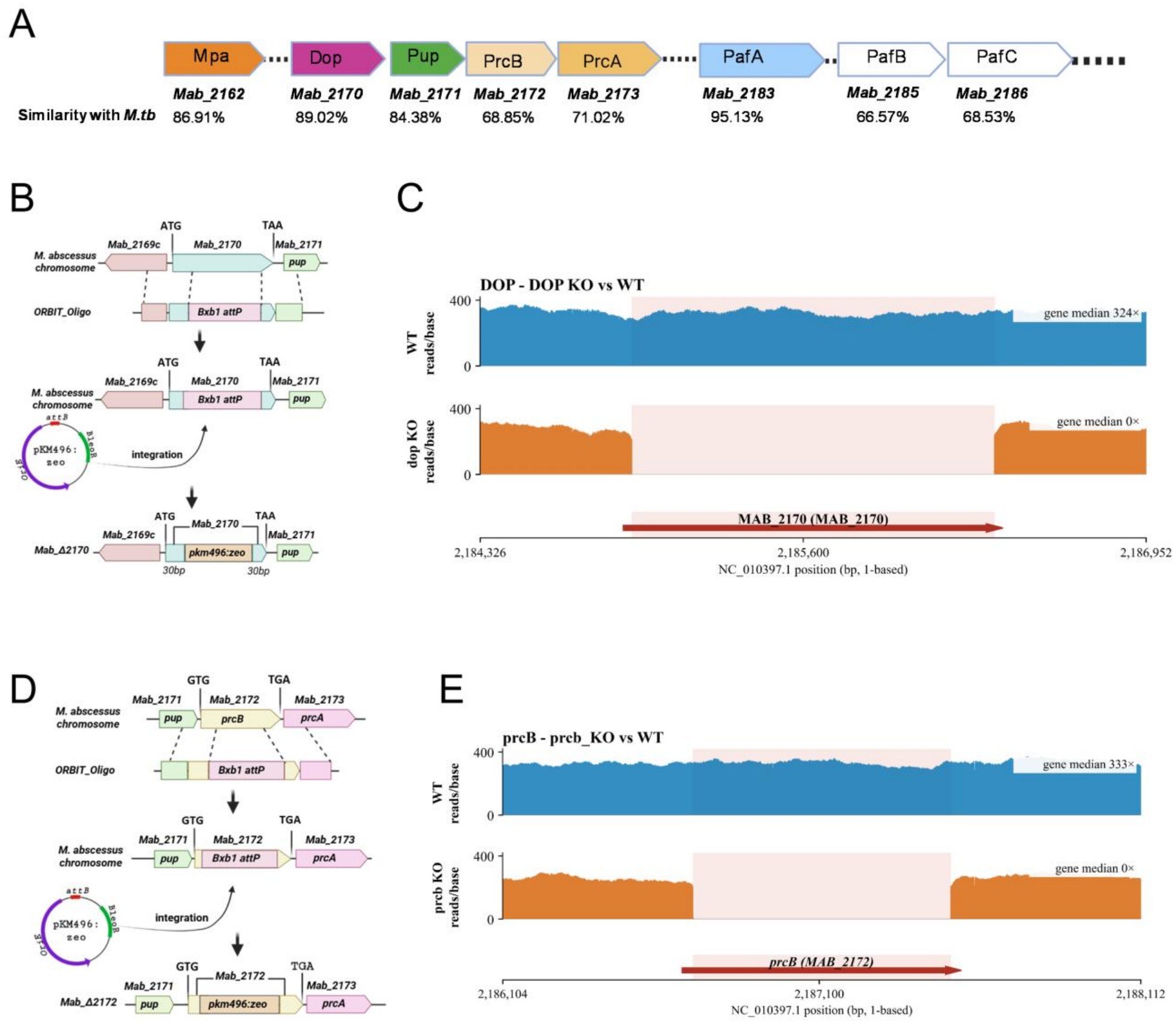
Characterisation of *Mab_2170* and *Mab_2172* mutants A. Schematic diagram of the predicted *M. abscessus* 20S proteasome locus. B. Schematic representation of *Mab_2170* knockout generation using ORBIT. C. Whole genome sequencing reads from the Δ*Mab_2170* knockout strain was aligned with the (WT) *M. abscessus* subsp. *abscessus* ATCC 19977 (CIP 104536ᵀ) smooth reference genome. IGV visualisation shows the genomic deletion in the *Mab_2170* knockout strain. D. Schematic representation of *Mab_2170* knockout generation using ORBIT. E. Whole genome sequencing reads from the Δ*Mab_2172* knockout strain was aligned with the (WT) *M. abscessus* subsp. *abscessus* ATCC 19977 (CIP 104536ᵀ) smooth reference genome. IGV visualisation shows the genomic deletion in the *Mab_2172* knockout strain.

**Supplementary Figure 4:**
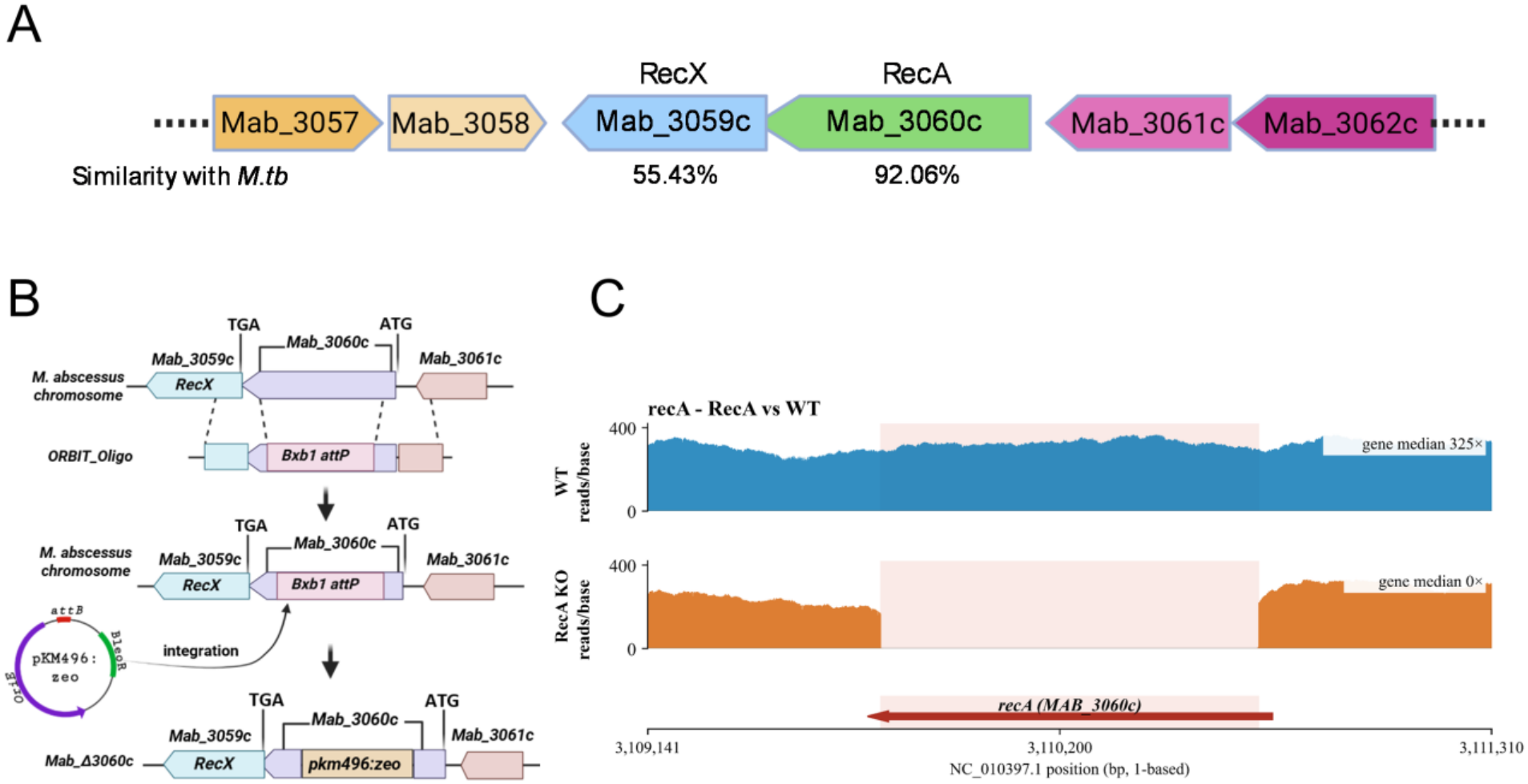
Characterisation of *Mab_3060c* mutant A. Schematic representation of predicted RecA gene in M. abscessus genome locus. B. Schematic representation of *Mab_3060c* knockout generation using ORBIT. C. Whole genome sequencing reads from the Δ*Mab_3060c* knockout strain was aligned with the (WT) *M. abscessus* subsp. *abscessus* ATCC 19977 (CIP 104536ᵀ) smooth reference genome. IGV visualisation shows the genomic deletion in the *Mab_2170* knockout strain.

